# Patchy resource distribution promotes phenotypic specialization and genomic differentiation in freely dispersing populations of *Pseudomonas fluorescens*

**DOI:** 10.64898/2026.12.07.772036

**Authors:** Chimaroke Onyeaghala, Oluwabusola Asenuga, Dakota Kosiorek, Qiyaamah Brame, Natasha Orellana, Mahfuza Akter, Susan Bailey

**Affiliations:** Department of Biology, Clarkson University, Potsdam, NY 13699, USA

## Abstract

Evolving populations are shaped by the complex environments that they inhabit. Spatial structure and heterogeneity can drive genomic and phenotypic divergence through their impacts on selection and genetic drift. However, when individual movement rates are high, migration across heterogeneous environments may overwhelm divergent evolution. Direct tests of the impacts and balance of these processes in spatially structured environments remain difficult. Here, we use a microbial experimental evolution approach to test how spatial heterogeneity of a food resource (glucose) affects replicate populations of *Pseudomonas fluorescens*, evolved on solid agar plates with a semi-solid agar overlay allowing free movement of cells throughout their environment. After ∼150 generations of evolution in two contrasting environments: 1) uniform (glucose distributed evenly throughout the agar plate), and 2) patchy (the same total glucose concentrated in a 1-cm central patch), we quantified genomic and phenotypic evolution. Genomic and, to a lesser extent, phenotypic divergence was observed within all populations, however populations evolved in the patchy environments exhibited significantly greater genomic differentiation alongside divergence in growth dynamics and chemotactic behavior. Competitive fitness assays showed that local adaptation had emerged within the patchy environment – significant fitness trade-offs were seen when comparing subpopulations assayed in their “home” versus “away” locations within their agar plate environment. These results provide a direct look at how the spatial arrangement of resources can drive specialization and shape divergent evolutionary trajectories in populations evolving in a continuous yet spatially heterogeneous environment.

## Introduction

Natural environments are rarely homogeneous. Organisms commonly encounter spatial variation in resource availability, temperature, moisture, and other ecological conditions that can influence their survival and reproduction. Such variation exposes populations occupying different locations to contrasting selective pressures, potentially favoring different evolutionary responses and contributing to genetic and phenotypic divergence (Endler, 1977; Kawecki & Ebert, 2004; Levene, 1953). However, environmental differences do not always lead to evolutionary divergence, particularly when individuals move freely between habitats. The extent to which populations differentiate also depends on how environmental conditions vary across space relative to the homogenizing effects of gene flow (Kawecki & Ebert, 2004; Lenormand, 2002). Understanding how the evolutionary processes of mutation, drift, selection, and migration operate in spatially heterogeneous environments is therefore essential for explaining the emergence and maintenance of evolutionary diversity.

The spatial distribution of resources represents an important component of environmental heterogeneity because it can influence both the ecological conditions experienced by organisms and the interactions among them. When resources are distributed unevenly, individuals occupying different locations may encounter differences in resource availability, population density, and competition, potentially altering the fitness advantages associated with particular traits. Theoretical work has shown that resource competition can promote evolutionary diversification under some spatially heterogeneous conditions, although the outcome depends on the ecological and demographic characteristics of the system (Day, 2000). Similarly, (Jasmin & Kassen, 2007) distinguished between environmental contrast (reflecting differences in the conditions favoring particular phenotypes), and variation in productivity among habitats. Their experiments with *Pseudomonas fluorescens* demonstrated that both components can influence evolutionary outcomes, with environmental contrast associated with the maintenance of genetic diversity and relative productivity influencing the direction of adaptation. These findings suggest that the evolutionary consequences of resource heterogeneity depend not simply on the presence of different environments but also on the nature and distribution of the resources available within them.

Experimental evolution has provided important evidence that spatial structure and environmental heterogeneity can influence microbial diversification. In a classic study, (Rainey & Travisano, 1998) demonstrated that initially identical populations of *Pseudomonas fluorescens* rapidly diversified into distinct ecological morphotypes in spatially structured static microcosms, whereas diversification was reduced under well-mixed conditions. Subsequent experiments in other kinds of structured environments showed that maintaining spatial population structure could promote diversification in microbial populations (Habets et al., 2006), while the arrangement of different carbon resources influenced evolutionary responses and ecological specialization (Bailey & Kassen, 2012). More recently, (Van Houte et al., 2021) demonstrated that spatial resource heterogeneity in compost promoted the evolution of resource specialists, providing evidence for the importance of heterogeneous conditions in a more natural microbial environment. Together, these studies establish that spatial structure and localized ecological opportunities are powerful drivers of microbial evolutionary divergence.

The extent to which spatial resource heterogeneity drives genomic divergence in continuous environments depends on how mutation, selection, genetic drift, and dispersal interact across different local environments. When contrasting resource conditions favor different traits, divergent selection can promote local adaptive differentiation by favoring mutations that confer local fitness advantages (Blanquart et al., 2013; Kawecki & Ebert, 2004; Levene, 1953; Wadgymar et al., 2022). At the same time, spatial variation in resource availability may generate local differences in population growth and size, directly altering both the supply of new mutations and the strength of genetic drift (Gralka et al., 2016). Dispersal throughout this environment further complicates these dynamics. Random movement of bacteria may homogenize populations by redistributing genotypes across space, but it can also facilitate adaptive evolution by introducing beneficial variants into new regions (Garant et al., 2007; Kryazhimskiy et al., 2012; Lenormand, 2002; Tigano & Friesen, 2016). Moreover, motile bacteria in a continuous space with chemical gradients rarely disperse randomly; instead, cells bias their movement chemotactically toward favorable nutrients (Cremer et al., 2019; Edelaar & Bolnick, 2012; Keegstra et al., 2022; Liu et al., 2019), making motility and chemotaxis both mediators of gene flow and potential targets of selection. Because nutrients also diffuse and are depleted through consumption over time, neighboring subpopulations experience shifting local conditions, and so the emerging genomic divergence in heterogeneous environments reflects the ongoing interactions between mutation, selection, drift, and dispersal.

Much of our understanding of evolution in heterogeneous environments comes from theoretical models (Day, 2000; Levene, 1953; Yeaman & Otto, 2011) and experiments involving discrete habitats, distinct resource types (Bailey & Kassen, 2012; Barrett et al., 2005; Jasmin & Kassen, 2007; Kassen, 2002), or experimentally regulated dispersal (Bell & Gonzalez, 2011; Venail et al., 2008). Although these approaches have provided important insights, they do not fully capture the dynamics of spatially continuous systems in which organisms can move freely across space and any variation in resources. Directly testing how spatial resource heterogeneity affects evolutionary adaptation and diversification requires a continuous, spatially structured experimental system, pairing whole-genome sequencing with reciprocal transplant fitness assays and targeted measurements of resource use and movement behavior.

Here, we used experimental evolution to investigate how the spatial distribution of a single resource influences genomic and phenotypic differentiation in populations of *Pseudomonas fluorescens* SBW25. Replicate populations were evolved for 21 days on spatially structured, semi-solid agar plates under two resource treatments: a heterogeneous environment (hereafter *patchy*) in which glucose was concentrated in a central patch and a uniform environment in which the same amount of glucose was distributed evenly throughout. Populations were initiated by distributing isogenic bacteria across the plates, exposing bacteria in different spatial locations to contrasting resource regimes while retaining continuity of the environment and so opportunity for movement between regions. We predicted that patchy environments would drive greater genomic and phenotypic differentiation between neighboring center and edge subpopulations than uniform environments. We used whole-genome sequencing of center and edge subpopulations to compare genomic composition and identify repeated mutations. To explore phenotypic changes, we examined the evolved populations’ growth dynamics across different glucose concentrations, as well as their chemotactic behavior, and used competitive fitness assays to measure evolutionary adaptation across spatial location and environment. We saw greater genomic divergence, accompanied by local adaptation and phenotypic specialization in the patchy-evolved populations compared to those populations evolved in the uniform environment, allowing us to observe how spatial resource heterogeneity influences microbial evolutionary trajectories.

## Materials and methods

### Bacterial strains, culture media, and spatial evolution environment

Clonal isolates of *Pseudomonas fluorescens* SBW25 carrying either a neutral lacZ marker (LacZ^+^) or lacking the marker (LacZ^−^) (Silby et al., 2009) were used throughout this study. The two strains are isogenic except for the insertion of the lacZ marker, which allows colonies to be distinguished during competition assays. Colonies carrying the marker formed blue colonies on agar plates supplemented with 40 mg/L 5-bromo-4-chloro-3-indolyl-β-D-galactopyranoside (X-gal), whereas LacZ^−^ colonies remained pale yellow.

The experiment was conducted on standard M9 minimal medium (Sambrook & Russell, 2001) supplemented with 15 mg/L CaCl2, 0.5 g/L MgSO4, and glucose as the sole carbon source. To establish spatially structured environments containing equal total glucose (26.6 mg per plate), 40 ml of M9 medium solidified with 1.5% agar was poured into 90 × 15 mm Petri dishes and allowed to solidify at room temperature for 24 h. For homogeneous (hereafter *uniform*) plates, glucose was incorporated directly to the base medium at 0.664 mg/mL (3.69 mM). For heterogeneous (hereafter patchy) plates, glucose-free base plates were poured, a central 1-cm cavity was excised using the wide end of a sterile P1000 pipette tip, and the cavity was filled with 400 µL of 1.5% M9 agar containing 66.4 mg/mL (368.6 mM) glucose and left to solidify for 5 min. Finally, all plates were overlaid with 900 µL of glucose-free, semi-solid 0.4% M9 agar to allow bacterial dispersal while maintaining spatial structure, and allowed to solidify for approximately 10 min prior to inoculation. Validation of the maintenance of a spatial glucose gradient across the 24-h transfer interval and ancestral growth dynamics under low glucose concentrations are described in the Supplementary Information (Supp. Methods; Supp. Figs. 1–2).

**Figure 1.**
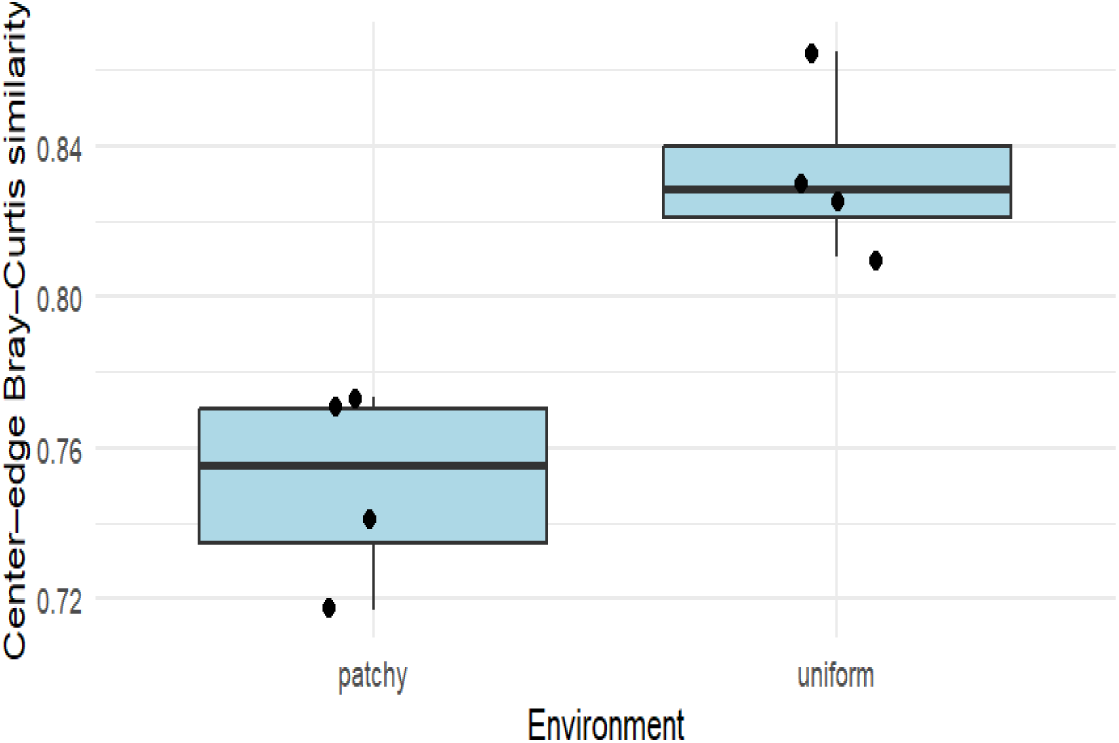
Pairwise gene-level Bray–Curtis similarity between neighboring center and edge subpopulations in patchy and uniform environments. Bray–Curtis similarity was calculated from the frequencies of all genic mutations. Similarity values range from 0 (completely dissimilar mutation profiles) to 1 (identical mutation profiles). Points represent the Bray–Curtis similarity between center and edge subpopulations within a replicate population. and boxplots show a summary for that environment, with median (center line), upper/ lower quartiles (box limits) and max/ min values within 1.5 x the interquartile range. **Alt text:** Box plot of center–edge genomic similarity within each replicate plate, for patchy and uniform environments. Patchy plates show lower similarity between their center and edge subpopulations (about 0.72 to 0.77) than uniform plates (about 0.81 to 0.87), indicating greater center–edge divergence in the patchy environment.

**Figure 2.**
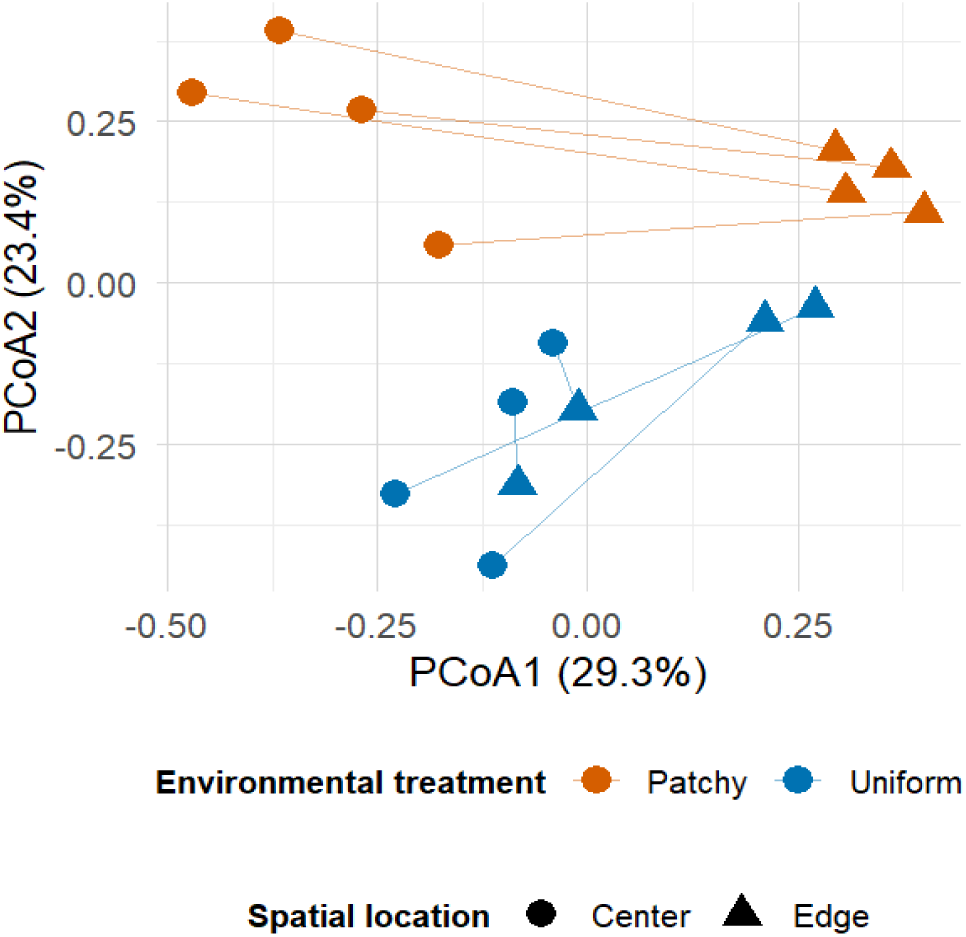
Principal coordinates analysis (PCoA) of evolved populations based on pairwise Bray–Curtis dissimilarity. Bray–Curtis dissimilarities were calculated from the gene-level frequencies of all genic mutations. Each point represents one sub-population (circles: centers, triangles: edges) with lines connecting the subpopulations within a replicate population. Colors indicate environmental treatment (patchy or uniform). Distances between points represent differences in the identity and frequencies of genic mutations. **Alt text:** Principal coordinates plot of genomic dissimilarity among 16 evolved subpopulations, with lines joining the center and edge subpopulations of each replicate plate. Centers lie to the left and edges to the right along the first axis, with the widest separation in the patchy treatment, and patchy and uniform subpopulations separate along the second axis.

**Figure 3.**
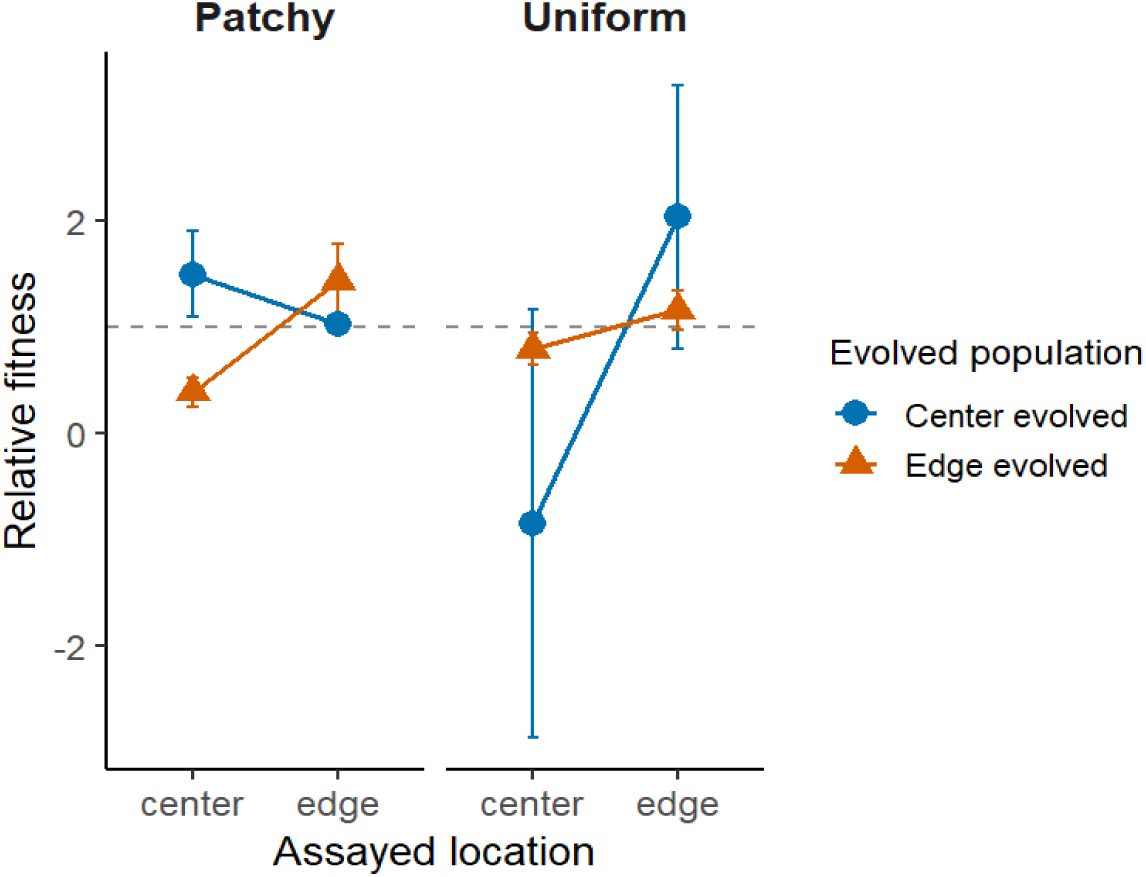
Competitive fitness of evolved populations assayed across spatial locations. Relative competitive fitness of patchy-center, patchy-edge, uniform-center, and uniform-edge evolved populations when assayed at the center (circles) or edge (triangles) of the experimental environment. Points show mean relative fitness ± SE. The dashed horizontal line at 1 indicates fitness equivalent to the ancestor, and lines connect center– and edge-assay estimates for each evolved population group. **Alt text**: Line plot of mean relative fitness, with standard error bars, for center– and edge-evolved populations assayed at the center and edge of patchy and uniform plates. In the patchy environment, each population is fitter at its home location: edge-evolved populations perform well at the edge but poorly at the center, and center-evolved populations perform best at the center. In the uniform environment, the pattern is inconsistent, and estimates for center-evolved populations are highly variable.

### Evolution experiment

Four independent replicate populations were evolved in each of the two spatial resource environments. To initiate the experiment, *Pf* SBW25 LacZ+ and *Pf* SBW25 LacZ- were grown from frozen for 24 h, each in 5 mL LB media, shaken at 28°C. To inoculate each replicate experimental population, a sterile inoculating loop was used to spread 250 µL of the LacZ+ strain at the plate centers (corresponding to the glucose-rich patch in the patchy treatment), and 250 µL of the LacZ- strain over the surrounding agar. Populations were incubated at 28°C and propagated daily for 21 days (∼150 bacterial generations) onto fresh plates via sterile velvet replica plating (Lederberg & Lederberg, 1952), preserving the relative spatial arrangement of each evolving population across transfers. Every 48 h, agar plugs were excised using the wide end of a sterile P200 pipette tip from the plate center and four peripheral edge positions (with intermediate midpoint samples collected every 7 days) and archived at −80°C in 15% glycerol for downstream phenotypic and genomic analyses.

### DNA extraction, whole-genome sequencing, and mutation calling

To characterize genomic evolution across spatial environments, 16 evolved subpopulations from day 21 (∼150 generations of evolution) were selected for whole-genome sequencing, comprising the center subpopulation and one representative edge subpopulation from each of the four replicate populations per treatment (patchy and uniform). Genomic DNA was extracted from these 16 evolved subpopulations, as well as from the ancestral *Pseudomonas fluorescens* SBW25 strain, using the DNeasy Blood & Tissue Kit (Qiagen, Hilden, Germany) according to the manufacturer’s protocol for Gram-negative bacteria. Whole-genome sequencing was performed by SeqCenter (Pittsburgh, PA) on an Illumina NovaSeq X Plus platform. Raw sequencing reads were quality filtered and adapter trimmed using fastp (v1.3.4; (Chen et al., 2018)), with an average of 98% of reads retained after quality control. Mutations were identified using breseq (Barrick et al., 2014) in polymorphism mode with default parameters (minimum polymorphism cutoff at 5%), using the *P. fluorescens* SBW25 reference genome (NC_012660.1), to identify segregating mutations and estimate allele frequencies within each subpopulation.

### Mutation spectrum analyses

To characterize the genomic variation, all mutations identified by breseq were classified according to mutation type, including synonymous, nonsynonymous, intergenic single nucleotide polymorphisms (SNPs), noncoding SNPs, pseudogene mutations, nonsense mutations, and small insertions/deletions (indels). Mutation counts were summarized for each evolved subpopulation.

To determine whether the distribution of mutation categories differed among environmental treatments (patchy versus uniform) and spatial locations (center versus edge), mutation counts were compared using Pearson’s chi-square tests of independence. Mutation classes with low expected counts (pseudogene and nonsense mutations) were excluded from these analyses to satisfy the assumptions of the chi-square test. Hierarchical log-linear models were fitted to contingency tables of mutation counts using maximum-likelihood estimation (Venables & Ripley, 2002). Nested models with and without a treatment × location interaction term were compared using likelihood-ratio tests to evaluate whether the interaction significantly improved model fit.

### Genomic differentiation analyses

To quantify genomic similarity between neighboring populations, pairwise Bray–Curtis similarity values were calculated from the frequencies of all genic mutations identified by breseq, including synonymous, nonsynonymous, small insertions and deletions (indels), nonsense, and pseudogene mutations. Intergenic mutations were excluded because they could not be readily assigned to specific genes. A gene-by-subpopulation matrix was constructed in which each row represented one of the 16 evolved subpopulations and each column represented a gene carrying at least one genic mutation across the experiment. Matrix entries corresponded to the frequencies of genic mutations estimated by breseq, and when multiple mutations occurred within the same gene in a population, their frequencies were averaged to generate a single gene-level frequency for that gene.

Bray–Curtis dissimilarities were calculated using the vegdist() function in the vegan package (Oksanen et al., 2025) in R (R Core Team, 2024). Because Bray–Curtis incorporates both the identity of mutated genes and their frequencies, subpopulations with similar mutation profiles have lower dissimilarity values than subpopulations with distinct genomic compositions. Dissimilarity values were converted to similarity values (1 − Bray–Curtis dissimilarity) for ease of interpretation. Comparisons were performed between neighboring center and edge subpopulations within each replicate plate separately for the patchy and uniform treatments.

To visualize patterns of genomic differentiation among evolved populations, principal coordinates analysis (PCoA) was performed on the Bray–Curtis dissimilarity matrix generated from the frequencies of all genic mutations. PCoA was conducted using the cmdscale() function in R, and the first two principal coordinate axes were used to visualize differences in genomic composition among subpopulations. To determine whether genomic composition differed among environmental treatments and spatial locations, a permutational multivariate analysis of variance (PERMANOVA, 10,000 permutations) was performed using the adonis2() function in the vegan package with environmental treatment, spatial location, and their interaction included as explanatory variables.

### Phenotypic assays

The growth dynamics of all 16 evolved subpopulations sampled from day 21 (along with ancestral control populations) were assayed using 96-well microplates containing liquid M9 medium supplemented with four different concentrations of glucose (0.1, 1, 10, and 100 mM), across two independent replicate runs. Optical density (λ = 600 nm) was measured every hour for 24 h, and the resulting data for each well were fitted to a standard logistic growth model using the SummarizeGrowth function in the growthcurver package (Sprouffske & Wagner, 2016) in R, estimating intrinsic growth rate (r) and carrying capacity (K). Parameter estimates were averaged across replicate wells and assay runs to obtain a single mean r and mean K per evolved subpopulation at each glucose concentration. To evaluate overall phenotypic divergence in growth across glucose concentrations, we performed a principal component analysis (PCA) on the mean r and K values across all four glucose concentrations (eight traits total, all variables centered and scaled to unit variance). To test for multivariate phenotypic differences among the evolved subpopulations, we conducted a permutational multivariate analysis of variance (PERMANOVA, 10,000 permutations; adonis2 in the vegan package in R) on the Euclidean distance matrix of standardized trait values, with evolutionary environment (patchy vs. uniform), spatial location (center vs. edge), and their interaction as fixed factors. Homogeneity of multivariate dispersions among treatment groups was evaluated using betadisper and permutest. To identify the specific trait axes driving divergence, we used ANOVAs to test the effects of environment, spatial location, and their interaction on the first two principal components (PC1 and PC2), followed by Tukey’s HSD post-hoc pairwise comparisons (emmeans package; (Russell V. Lenth; Julia Piaskowski, 2026).

Chemotactic bias toward glucose was assayed for all evolved subpopulations and the ancestral strain on patchy agar plates. Evolved subpopulations and the ancestor were grown separately in LB medium for 24 h at 28°C with shaking at 240 rpm. Cells from 500 µL of each culture were pelleted by centrifugation (10,000 rpm, 5 min) and washed twice in 200 µL sterile saline (NaCl) to remove residual nutrients. Assay plates were prepared as described previously for the evolution experiment, except for an increase in the volume of semi-solid agar (0.4%) to 4 mL, to allow for easier quantification of movement. Four inoculation points were marked 2 cm from the plate center, each spaced 90° apart. The washed cell suspensions were used to inoculate 2 uL at each marked point, with two replicates per evolved subpopulation and two replicates of the ancestral strain on each plate. Plates were dried for ∼10 min with lids off in a biosafety cabinet and incubated for 24 h at 28°C. Plates were then photographed on a dark-field colony counter and the visible extent of each colony from its inoculation point toward (d_t) and away (d_a) from the central glucose patch was measured in ImageJ. Chemotactic bias (CB) was calculated for each inoculation point as CB = (d_t − d_a) / (d_t + d_a). To test for divergence among the evolved subpopulations, mean chemotactic for each subpopulation bias was analyzed using an ANOVA, with evolutionary environment (patchy versus uniform), spatial location (center versus edge), and their interaction as fixed effects. To test whether evolved subpopulations exhibited significant directional movement toward or away from the central glucose patch, estimated marginal means (emmeans package; Lenth and Piaskowski, 2026) for each environment-by-location group were compared against zero (unbiased directional movement) using two-sided one-sample t-tests. Finally, to test whether evolved subpopulations diverged from the ancestral chemotactic bias, each evolved group was compared against the ancestor estimate using Dunnett’s post-hoc contrasts with P-values adjusted for multiple comparisons.

### Competitive fitness assay

Competitive fitness assays were performed to quantify the relative fitness of evolved subpopulations against the ancestral strain in assay environments matching the resource distribution under which they had evolved (patchy or uniform). Whole-genome sequencing and visual inspection of colonies confirmed that the LacZ+ lineage had fixed in all evolved center and edge subpopulations by day 21, and so all evolved subpopulations were competed against the ancestral LacZ- strain.

Prior to competition, evolved subpopulations and the LacZ- ancestor were grown separately in LB medium for 24 h at 28°C with shaking at 240 rpm, then washed in saline (NaCl) to remove residual nutrients. Equal volumes of evolved and ancestral cultures were mixed and diluted 10-fold, and 200 µL of the diluted mixture was inoculated onto patchy or uniform assay plates, depending on the evolution environment of the strain being tested, and spread evenly across the plate surface by gently tilting and rotating the plate until the inoculum covered the entire surface. Competition plates were incubated for 24 h at 28°C.

Initial competitor densities were estimated from the mixed inoculum via serial dilution and colony-forming unit (CFU) enumeration on M9 glucose agar plates supplemented with X-gal. After 24 h, agar plugs were collected from the center and edge of each assay plate using the wide end of a sterile P200 pipette tip, resuspended in saline, serially diluted, and plated on X-gal agar to determine final competitor densities.

Relative fitness (*w*) of each evolved subpopulation was calculated as the ratio of Malthusian parameters of the evolved ( □_ □) and ancestral ( □_ □) competitors (Lenski et al 1991):

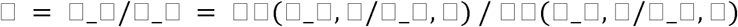

where w = 1 indicates equal fitness, w > 1 indicates higher fitness of the evolved subpopulation relative to the ancestor, and w < 1 indicates lower relative fitness.

To test for differences in competitive fitness across treatments, we fitted a linear model with evolutionary environment (patchy vs uniform), evolved location (center vs edge), assay location (center vs edge), and all interactions as fixed effects. Significance was assessed using type III F-tests (lmerTest; (Kuznetsova et al., 2017)). Because the full model showed no significant effects, a separate model including evolved location, assay location and their interaction was then fitted to the patchy-environment data alone. Pairwise comparisons of assay locations within each environment and evolved-location combination were obtained from estimated marginal means (emmeans) (Russell V. Lenth; Julia Piaskowski, 2026), with P-values adjusted using the Holm method (Holm, 1979). All statistical analyses were performed using R (R Core Team, 2024)

## RESULTS

### Genomic evolution

To characterize the genomic changes that accumulated during experimental evolution, we first quantified the spectrum of mutations identified across all evolved populations. Whole-genome sequencing of the 16 evolved samples identified a total of 1,120 mutations and so a mean of 70 mutations per sample, representing a broad range of mutation types. The majority of mutations occurred in intergenic regions, with a total of 971 mutations (86.7%), of which 910 are SNPs and 61 are small indels. Protein-coding mutations comprised a smaller proportion of the observed variation and included 71 nonsynonymous (6.3%), 27 synonymous (2.4%) mutations, and 16 small indels (1.4%). Additional mutation classes included 18 noncoding mutations (14 SNPs and 4 small indels) and 16 pseudogene mutations.

We next examined whether the distribution of mutation categories differed between environmental treatments and spatial locations. Mutation category composition did not differ significantly between the patchy and uniform environments (Pearson’s χ² = 2.54, df = 4, *P* = 0.637). In contrast, center and edge populations exhibited significantly different mutation spectra (Pearson’s χ² = 11.40, df = 4, *P* = 0.022). When analyzed separately within each treatment, mutation category composition did not differ significantly between center and edge populations in either the uniform (χ² = 5.74, df = 4, *P* = 0.219) or patchy (χ² = 6.73, df = 4, *P* = 0.151) environments.

To determine whether mutation category distributions were jointly influenced by environmental treatment and spatial location, hierarchical log-linear models were fitted to the mutation count data. Incorporating a treatment × location interaction did not significantly improve model fit relative to the independence model (ΔDeviance = 0.42, df = 1, *P* = 0.519), indicating that mutation category composition was not significantly associated with the interaction between treatment and spatial location.

### Spatial resource heterogeneity drives genomic divergence

We next asked whether spatial heterogeneity promoted genomic divergence among evolved populations. To quantify genomic differentiation, we calculated the gene-level Bray–Curtis similarity (Bray & Curtis, 1957) for each pair of center and edge subpopulations within a replicate population. The Bray-Curtis similarity index accounts for both the presence/absence of mutations and the frequency of those mutations within a sample, and ranges from 0, for completely distinct sets of mutations, to 1 for identical population genomic compositions. Comparisons were based on all genic mutations, including synonymous, nonsynonymous, small insertions and deletions (indels), nonsense, and pseudogene mutations. Center and edge subpopulations evolved in the patchy environments had significantly lower pairwise Bray–Curtis similarity than those evolved in the uniform environment (Wilcoxon rank-sum test, *W* = 0, *P* = 0.0286; Figure 1).

To further examine overall patterns of genomic differentiation among evolved populations, we performed principal coordinates analysis (PCoA) using the pairwise Bray–Curtis dissimilarities. The ordination revealed clear differences associated with both environmental treatment and spatial location (Figure 2). Patchy center and patchy edge populations occupied widely separated regions of ordination space, showing strong genomic differentiation between spatial locations with heterogeneous resource conditions. In contrast, center and edge populations in the uniform treatment were more closely positioned, although some separation by spatial location remained evident. Patterns observed in the ordination were supported by permutational multivariate analysis of variance (PERMANOVA). Environmental treatment accounted for 18.9% of the variation in genomic composition (R² = 0.189, P = 0.001), while spatial location accounted for 21.6% (R² = 0.216, P = 0.001). The interaction between treatment and location was also significant (R² = 0.094, P = 0.024), indicating that patterns of genomic differentiation between spatial locations differed between the patchy and uniform environments.

### Repeated high-frequency mutations suggest candidate adaptive loci

We observed evidence for adaptive genomic changes in three examples of high-frequency coding mutations that arose repeatedly in the same genes across replicate populations (Table 2). Among these, **fleN**, which encodes a regulator of flagellar biosynthesis, accumulated a total of six nonsynonymous mutations (3 unique mutations) across the four replicate patchy center subpopulations (and absent in the neighboring edge subpopulations), reaching allele frequencies as high as 55.2%. Additional repeat high-frequency mutation loci include wspF, a chemotaxis-associated gene that accumulated multiple coding indels, several of which reached fixation (100% frequency), and **PFLU0198**, which was repeatedly mutated across independent populations but generally remained at more intermediate frequencies. Other high-frequency coding mutations arose but were not observed in multiple replicate populations.

**Table 1.**
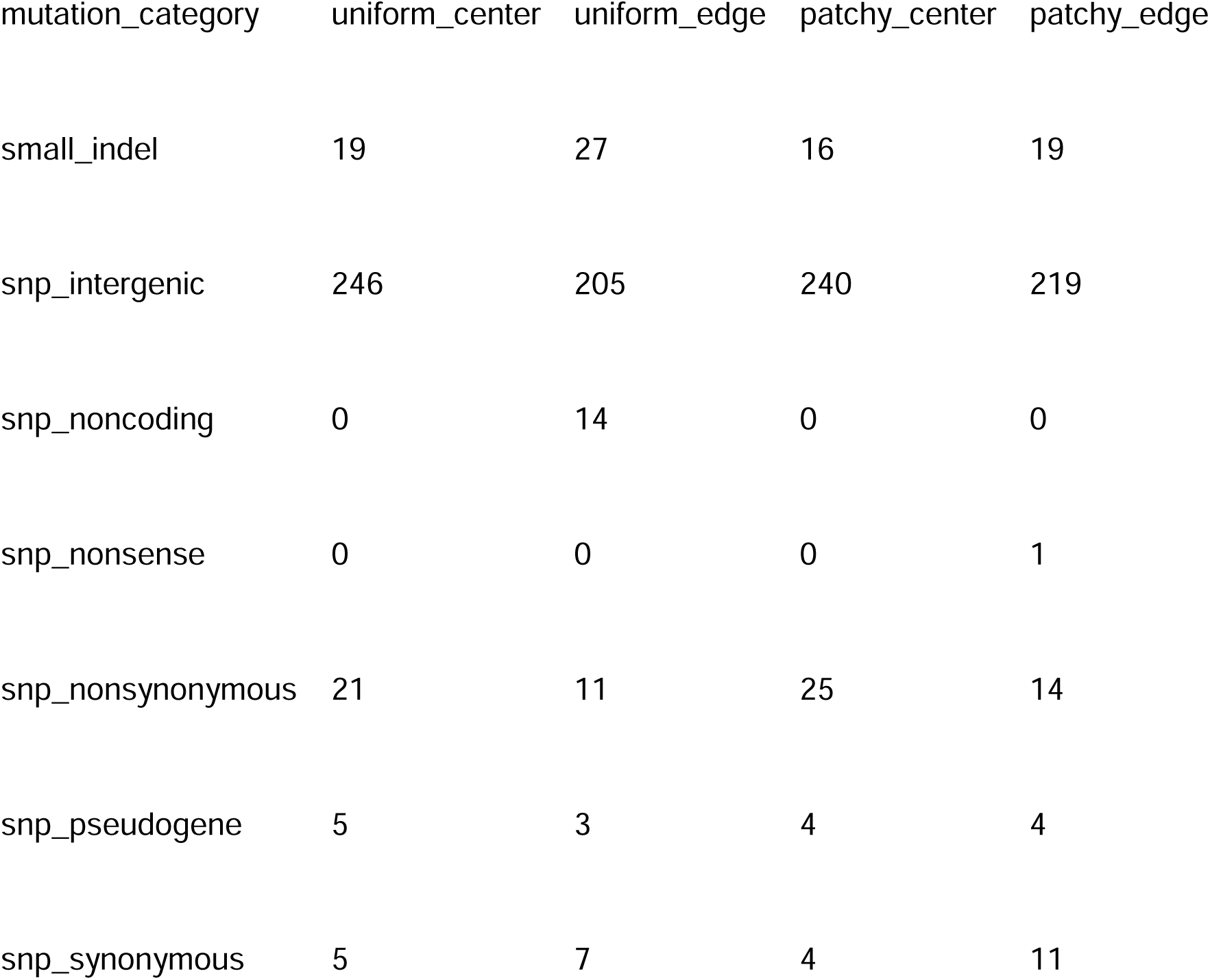
Distribution of mutation categories pooled across evolved replicate subpopulations in uniform and patchy environments. Mutation counts are grouped by resource distribution treatment (uniform or patchy) and spatial location (center or edge).

| mutation_category | uniform_center | uniform_edge | patchy_center | patchy_edge |
|---|---|---|---|---|
| small_indel | 19 | 27 | 16 | 19 |
| snp_intergenic | 246 | 205 | 240 | 219 |
| snp_noncoding | 0 | 14 | 0 | 0 |
| snp_nonsense | 0 | 0 | 0 | 1 |
| snp_nonsynonymous | 21 | 11 | 25 | 14 |
| snp_pseudogene | 5 | 3 | 4 | 4 |
| snp_synonymous | 5 | 7 | 4 | 11 |

**Table 2.**
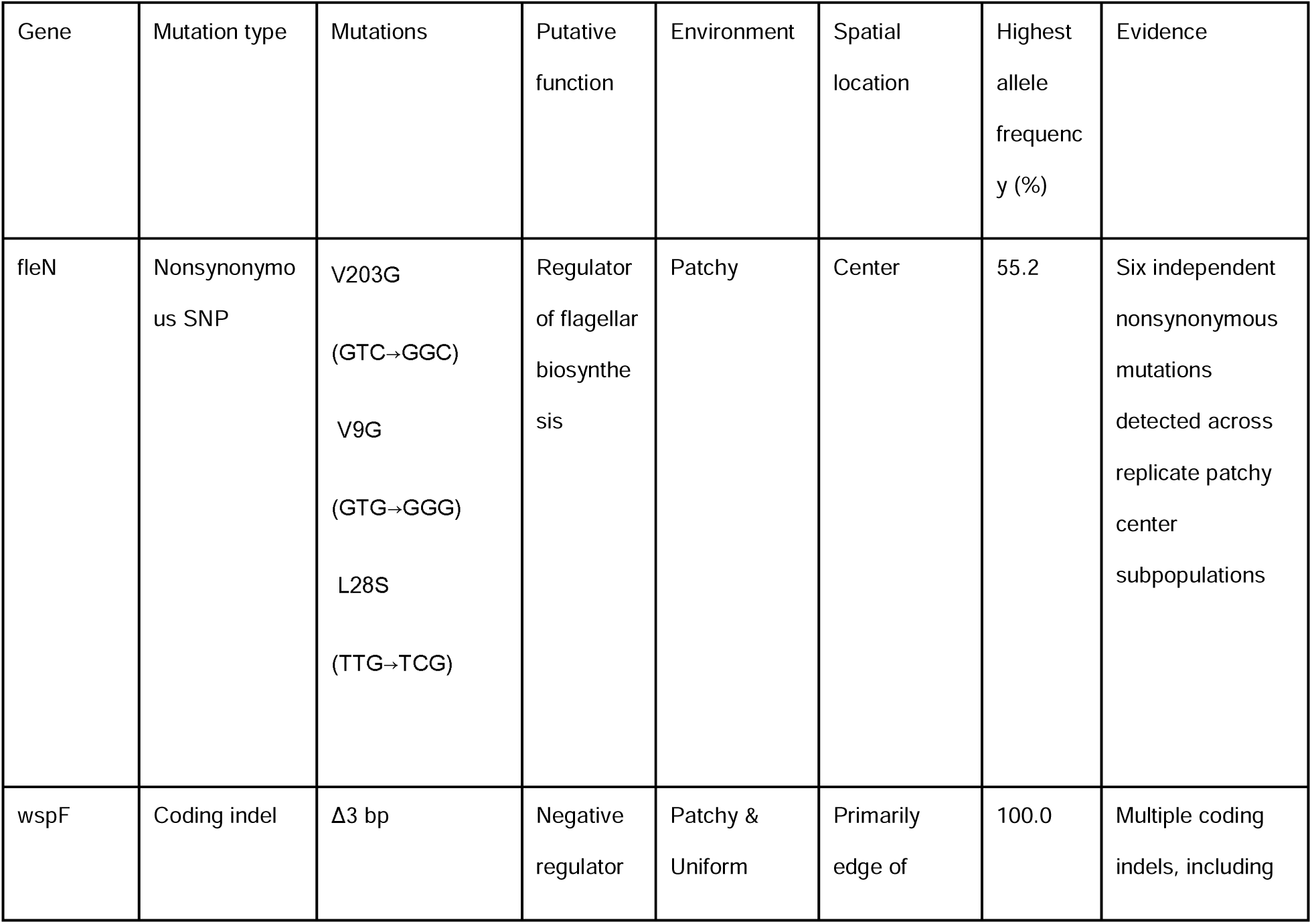
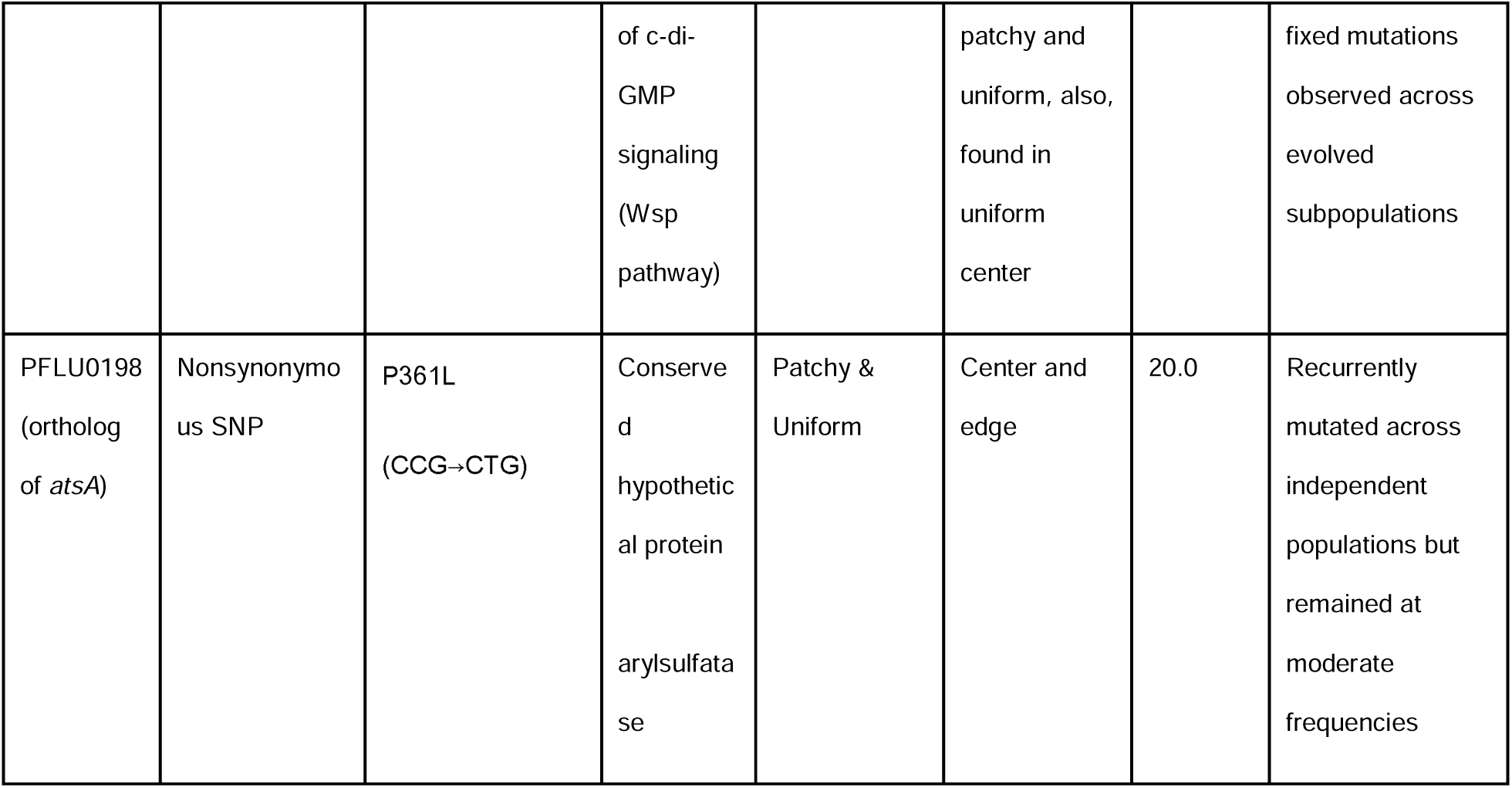
Recurrent high-frequency coding mutations. Genes carrying protein-altering mutations (nonsynonymous substitutions or coding indels) that reached frequencies ≥20% in at least one evolved population. Spatial location indicates where the high frequency alleles were detected.

| Gene | Mutation type | Mutations | Putative function | Environment | Spatial location | Highest allele frequency (%) | Evidence |
|---|---|---|---|---|---|---|---|
| fleN | Nonsynonymous SNP | V203G (GTC→GGC)<br>V9G (GTG→GGG)<br>L28S (TTG→TCG) | Regulator of flagellar biosynthesis | Patchy | Center | 55.2 | Six independent nonsynonymous mutations detected across replicate patchy center subpopulations |
| wspF | Coding indel | Δ3 bp | Negative regulator of c-di-GMP signaling (Wsp pathway) | Patchy & Uniform | Primarily edge of patchy and uniform, also, found in uniform center | 100.0 | Multiple coding indels, including fixed mutations observed across evolved subpopulations |
| PFLU0198 (ortholog of *atsA*) | Nonsynonymous SNP | P361L (CCG→CTG) | Conserved hypothetical protein<br>arylsulfatase | Patchy & Uniform | Center and edge | 20.0 | Recurrently mutated across independent populations but remained at moderate frequencies |

### Spatial resource heterogeneity drives fitness divergence and specialization

To test whether the observed genomic evolution gave rise to adaptation and spatial specialization, we conducted spatial reciprocal transplant assays, competing each evolved subpopulation against the ancestor in both center and edge locations of the environment in which they had evolved, giving us “home” and “away” measures for each subpopulation. In other words, patchy subpopulations were assayed at the center and edge of patchy plates, and uniform subpopulations were assayed at the center and edge of uniform plates. Relative fitness varied among evolved subpopulations by evolution environment (uniform versus patchy), evolution location (center versus edge) and assay location (“home” versus “away”). In the patchy environment, center-evolved subpopulations showed higher relative fitness when assayed at their “home” location (center mean fitness +/-SE: 1.49 +/-0.40) than at their “away” location (edge mean fitness +/-SE: 1.02 +/-0.05). Similarly, patchy-edge subpopulations exhibited higher relative fitness at their “home” location (edge mean fitness +/-SE: 1.43 +/-0.34) compared to their “away” location (center mean fitness +/-SE: 0.39 +/-0.14). In the uniform environment, edge subpopulations followed this same trend, with higher relative fitness at their “home” location (edge mean fitness +/-SE: 1.16 +/-0.18) compared to lower at their “away” location (center mean fitness +/-SE: 0.79 +/-0.16). On the other hand, the uniform-center subpopulations showed the opposite trend, with “home” fitness (center mean fitness +/SE: −0.84 +/-2.00) much less than “away” fitness (edge mean fitness +/-SE: 2.03 +/-1.24); however, the large variance around these fitness estimates makes them indistinguishable from those of the ancestor.

To test for differences in competitive fitness, we fitted a linear mixed-effects model including evolutionary environment, evolved location, and assay location. The full model revealed no significant main effects or interactions, including the three-way interaction between evolutionary environment, evolved location, and assay location (F_{1,60} = 1.011, P = 0.319). However, when the analysis was restricted to the patchy environment, we detected a significant interaction between evolved location and assay location ((F_{1,28} = 9.149), (P = 0.0053)), while neither factor showed a significant main effect.

### Spatial resource heterogeneity drives phenotypic divergence

*Growth dynamics –* To quantify phenotypic changes, we tested traits related to growth and movement. Growth dynamics of all evolved subpopulations were measured over 24 h in liquid M9 medium containing 0.1, 1, 10, or 100 mM glucose using a spectrophotometer, resulting in 24 h growth curve data. For each replicate growth curve, growth rate (r) and carrying capacity (k) were estimated, assuming logistic growth. A principal component analysis (PCA) of growth rates and carrying capacities across the four assayed glucose concentrations revealed significant phenotypic divergence among evolved populations (Fig. 4; PERMANOVA, environment: P = 0.0001, spatial location: P = 0.0019, environment x spatial location: P = 0.0393). Significant separation among groups occurred predominantly along PC1 (ANOVA, environment x location: P = 0.0017) and was primarily driven by growth rate and carrying capacity at higher glucose concentrations (10 – 100 mM). Post-hoc comparisons along PC1 showed significant differences between patchy-edge and uniform-edge subpopulations (Tukey HSD: p<0.0001) as well as a significant difference between patchy-center and patchy-edge subpopulations (P = 0.0155), whereas uniform-center and uniform-edge subpopulations in did not differ significantly (P = 0.2285).

**Figure 4:**
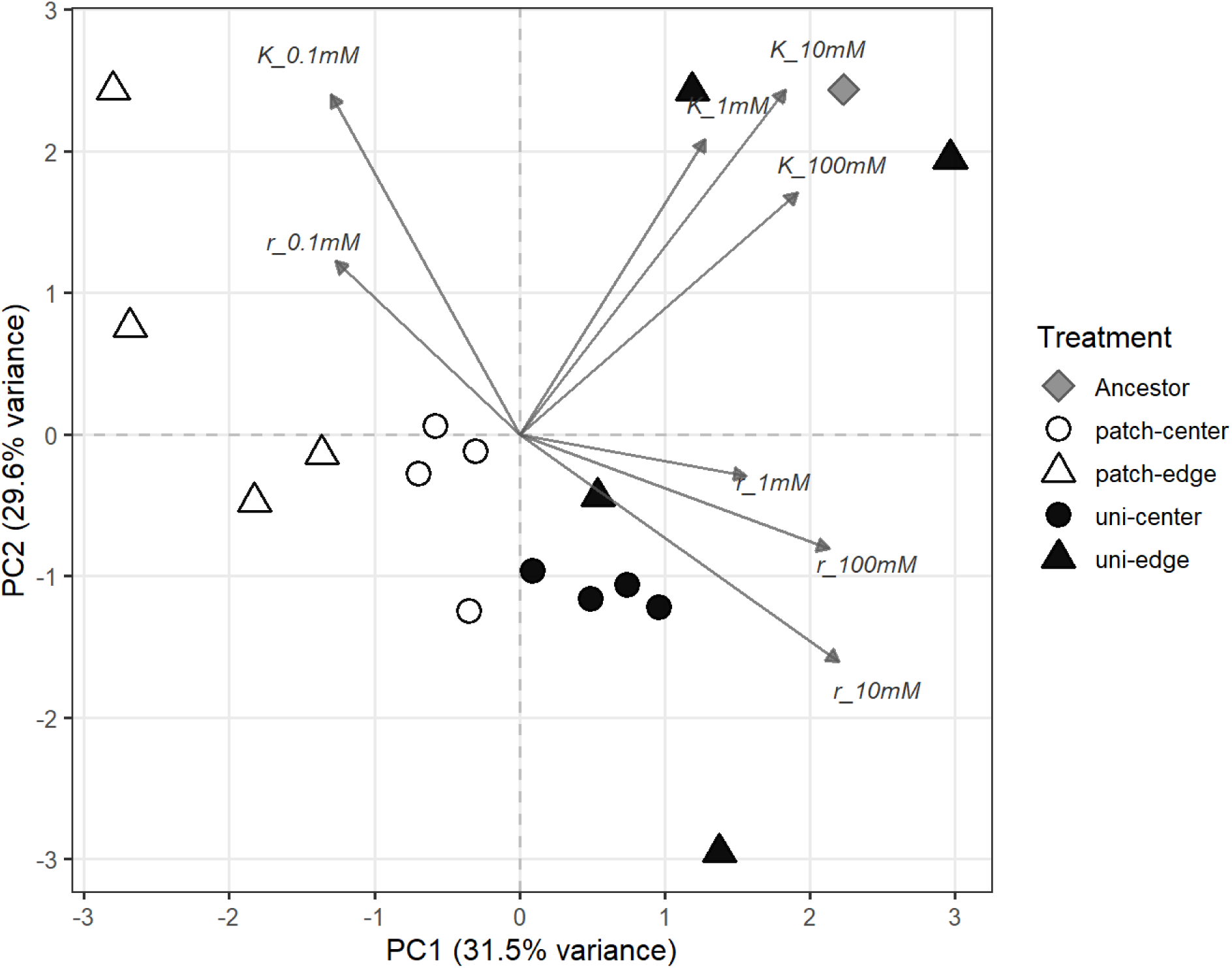
Principal component analysis (PCA) biplot of growth phenotypes across evolved populations and the ancestor. Points represent individual subpopulations coded by treatment group: uniform center (solid black circles), uniform edge (solid black triangles), patchy center (open circles), patchy edge (open triangles), and the ancestral strain (solid grey diamond). Arrows indicate the variable loadings for intrinsic growth rate (r) and carrying capacity (K) estimated from growth dynamics in four glucose concentrations (0.1 mM, 1 mM, 10 mM, 100 mM), scaled by their principal component scores. **Alt text:** Principal component analysis biplot of growth rate and carrying capacity measured at four glucose concentrations, with arrows showing each trait’s contribution. Patchy-edge populations shift toward traits associated with growth at low glucose, uniform-center populations shift toward fast growth at high glucose, patchy-center populations fall between them, and the ancestor lies apart from the evolved populations near the high carrying-capacity traits.

*Chemotactic bias—Evolved* differences in phenotype were also evident in chemotactic behavior in response to glucose (Figure 5). Chemotactic bias differed significantly between subpopulations evolved in patchy and uniform environments (ANOVA, evolution environment: P = 0.0034), whereas spatial location alone had no significant effect (P = 0.872). The evolution environment × location interaction approached significance (P = 0.063). Relative to unbiased directional movement (chemotactic bias = 0), patchy-center (P = 0.034) and patchy-edge populations (P < 0.0001) exhibited significant positive chemotactic bias (i.e., preferential movement towards glucose). In contrast, subpopulations evolved in the uniform environment did not have a significant chemotactic bias towards glucose (uniform-center subpopulations: P = 0.452; uniform-edge subpopulations: P = 0.229). When compared directly with the ancestral baseline (mean +/-SE = 0.1129 +/-0.0337), only uniform-edge populations differed significantly after correction for multiple comparisons (P = 0.012), with a significantly lower movement bias. Together, these results demonstrate that subpopulations evolved distinct phenotypes.

**Figure 5.**
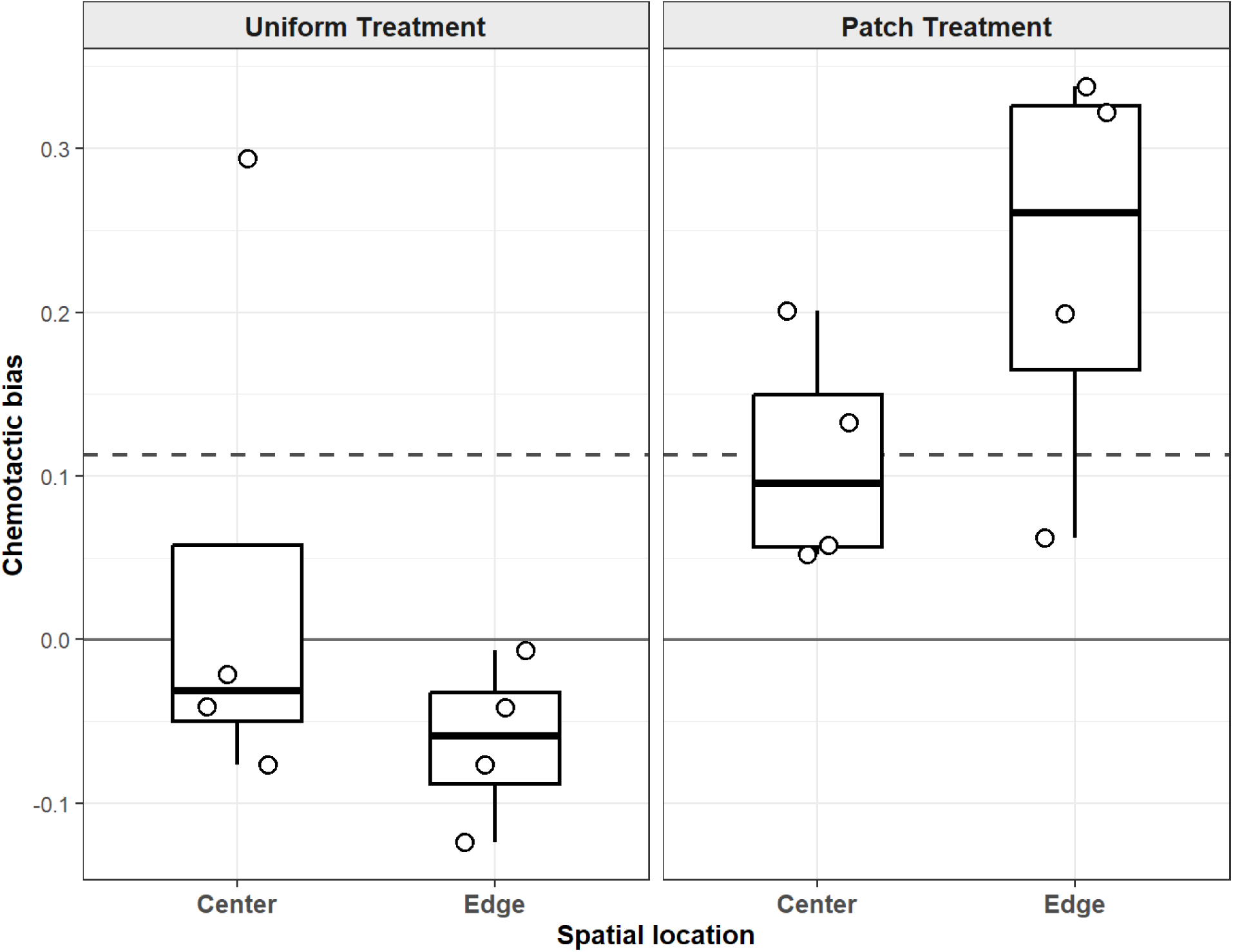
Chemotactic bias of evolved populations by evolution treatment (uniform vs. patchy) and spatial location within each treatment (center vs. edge). For each group, the bold horizontal line represents the median, boxes indicate the upper and lower quartiles, and whiskers extend to the most extreme data points within 1.5 times the interquartile range. Open circles indicate the mean chemotactic bias for each evolved population across replicate assays. The solid horizontal line at zero represents unbiased directional movement, and the dashed horizontal line indicates the estimated ancestral chemotactic bias. **Alt text:** Box plots of chemotactic bias toward glucose for center and edge populations in uniform and patchy treatments, with a dashed line marking the ancestral value. Patchy populations show positive bias, highest at the edge, whereas uniform populations have bias near or below zero, lowest at the edge, and both uniform groups fall below the ancestor.

## Discussion

We have shown that spatial structure and resource heterogeneity drive the evolution of both genomic and phenotypic divergence within spatially continuous experimentally evolved populations of *Pseudomonas fluorescens* cultured in semi-solid agar plate environments. While spatial structure alone drove genomic (and, to a lesser extent, phenotypic) divergence between distinct locations within uniform environments, populations evolved in heterogeneous environments (“patchy” plates) – where glucose was provided in a central patch – exhibited significantly greater genomic differentiation alongside divergence in growth dynamics and movement behavior. Competitive fitness assays showed that local adaptation emerged within the patchy plates, evidenced by clear fitness trade-offs between center– and edge-sampled subpopulations assayed in their home versus away conditions. These patterns align with theoretical and empirical expectations that environmental heterogeneity promotes evolutionary divergence when local environmental conditions impose contrasting selection pressures (Day, 2000; Jasmin & Kassen, 2007; Kawecki & Ebert, 2004). Below, we examine how divergent selection interacts with other eco-evolutionary processes to shape phenotypic and genomic outcomes.

### Spatial heterogeneity in resources drives genomic divergence

Comparisons of subpopulations sampled from within the same experimental environment showed significant evolved genomic divergence (both in putatively adaptive, e.g. nonsynonymous mutations, and neutral, e.g. synonymous and intergenic mutations). However, the pattern of genomic divergence differed by environment type, with significantly greater divergence seen between neighboring subpopulations evolved in the patchy plates compared to the uniform plates.

In the patchy plates, the central high-concentration glucose patch within an initial glucose-free landscape was designed to impose a strong environmental contrast in resources availability between the center and edge regions. Upon creation of the patch agar plates, glucose does begin to diffuse out from the central patch, lessening the initial contrast; however, substantial differences in resource availability do remain throughout the 24-hour transfer period (supp info fig 1). Thus, bacteria cells occupying the center versus edge were likely exposed to around a 100-fold difference in glucose concentration, ranging from 300 mM to 50 mM at the center and 0 mM to 0.35 mM at the edge throughout the 24-hour serial transfer period. Important to note also, ancestral Pf-SBW25 growth assays in minimal media supplemented with 0.1-0.9 mM glucose showed that the patchy edge regions could, indeed, support *P. fluorescens* population growth (supp info fig 2) and so were not just acting as ecological sinks for migrant cells from other regions of the environment.

Thus, this environmental contrast imposed divergent selection, driving subpopulations sampled from the center and edge regions of the patchy plates to evolve distinct genomic states, despite the physical continuity of the environment and the potential for gene flow.

### Spatial differences that are independent of imposed resource heterogeneity

The imposed differences in glucose concentration do not fully explain the evolved genomic patterns observed in our experiment. Significant and consistent genomic divergence, albeit less extreme, also evolved between center– and edge-sampled subpopulations in the uniform agar plate environments (Fig. 2). This observation suggests that even in an initially uniform resource distribution, other unanticipated physical or demographic differences between the edge and center of these agar plates drove adaptation. While the exact driving mechanisms are not clear, we suggest a few potential contributing factors. First, the physical boundary of the Petri dish imposes asymmetric glucose diffusion as cells deplete local resources through consumption; the agar at the edge of the plate can be replenished by diffusing glucose from about half planar field compared to locally depleted agar at the center of the plate. Second, the cells themselves are constrained in their movement at the edge relative to the center, potentially resulting in increased local cell density and intensified local competition for resources. Finally, subtle variations in agar depth due to meniscus forces during pouring, as well as differences in evaporation during incubation, may have impacted edge versus center conditions (the semi-solid 0.4% overlay may have become slightly firmer at the edges) and so bacteria movement and growth. Whatever the specific drivers, the genomic data are clear – additional selective pressures beyond that of the imposed resource heterogeneity are sufficient to drive moderate genomic divergence across our evolved populations.

### Spatial structure drives genomic divergence

Beyond the selective differences driven by resource heterogeneity, genomic differentiation within these spatially continuous agar plate environments was also influenced by migration, genetic drift, and mutation supply. In both the uniform and patchy agar plate environments, the physical distance between the center and edge sampling location (∼3.5 cm) restricted gene flow. Wild-type Pf-SBW25 moves through semi-solid 0.4% agar primarily by using their flagella to swim at migration rates on the order of 7-10 days (supp. fig. 4). Thus, gene flow was present but it was insufficient to homogenize subpopulations or overwhelm patterns of neutral and adaptive divergence in these environments.

We can think of the spatially continuous populations growing in these agar plate environments as networks of interconnected local neighborhoods, each with a small effective population size (Ne). Importantly, the daily serial transfer protocol reinforced this spatial structure while imposing recurring demographic bottlenecks. Cells were transferred to fresh plates daily via a sterile velvet replicator, preserving the relative spatial coordinates of local subpopulations, and passaging about 1% of the total population at each transfer. In these local subpopulations, genetic drift plays a heightened role in driving neutral genomic divergence, compared to in an unstructured well-mixed environment. In patchy plate environments, spatial variation in glucose availability created productivity gradients that further modulated local subpopulation sizes across the agar plates. These productivity gradients can have important impacts on evolutionary adaptation and diversification (Jasmin & Kassen, 2007). In the high-resource central patch, elevated local cell density increased effective population size, thereby increasing the total mutation supply, while dampening the impact of genetic drift. Conversely, in the low-resource edge regions, reduced local productivity decreases effective population size, restricting mutation supply and accentuating genetic drift. While drift likely amplified neutral divergence in these low-density edge regions, the strong genetic parallelism in motility-associated genes and repeatable phenotypic trade-offs demonstrate that divergent selection remained a primary driver of evolution in this system.

### Evolved phenotypic differences

Competitive fitness suggests local adaptation and trade-offs evolved in the patchy environment The genomic data are consistent with adaptive evolutionary divergence across space; however, demonstrating local adaptation requires evidence that the subpopulations have a fitness advantage in their spatial location compared to an alternative spatial location (Kawecki & Ebert, 2004). Our competitive-fitness assays revealed fitness differences consistent with local adaptation in the patchy treatment. Specifically, center-evolved subpopulations from the patchy treatment had higher mean relative fitness when assayed in their “home” conditions—the center of the patchy plates, compared to when they were assayed in contrasting location at the edge of the patchy plates. Similarly, edge-evolved subpopulations from the patchy treatment had higher mean relative fitness when assayed in their “home” location (the edge of the patchy treatment), compared to when they were assayed in contrasting conditions at the center of the patchy plates. A similar (albeit non-significant) trend was observed in the edge-evolved subpopulations from the uniform treatment – these sub-populations showed a higher mean relative fitness when assayed in their “home” location at the edge of the uniform compared to the center of the uniform plate. On the other hand, the center-evolved subpopulations from the uniform treatment showed a tremendous amount of variation in their competitive fitness, measured in both center and edge locations of the uniform environment, and so no evidence of local adaptation.

We suggest that much of the high variation observed in these uniform-center evolved subpopulations reflects true biological variation rather than experimental error, for two main reasons. First, all competitive fitness assay measures were all completed simultaneously following the same protocol, yet the variance observed in the other treatments was an order of magnitude smaller. Secondly, looking more closely at how the variation in competitive fitness is structured, reveals substantial variation both *among* the four replicate subpopulation means (var = 16.10) and *within* the assay replicates of each individual evolved subpopulation (var_1 = 0.025, var_2 = 10.15, var_3 = 66.88, var_4 = 0.036). We suggest that this high variation aligns with high nucleotide diversity observed both across the uniform-center subpopulations (mean π = 2.11 × 10^-6) and within each uniform-center subpopulation (π_1=1.91 × 10□□, π_2 = 1.89 × 10 □□, π_3 = 2.57 × 10 □□, and π_4 = 2.09 × 10 □□; see Fig. S4). Notably, uniform-center subpopulation 3 exhibited both the highest nucleotide diversity and the greatest fitness variance in center assays, indicating that stochastic sampling of diverse genotypes – or ongoing clonal interference – within genetically heterogeneous populations likely inflated assay variance. Work is ongoing to characterize individual genotypes isolated from these diverse populations.

### Adaptation to growth on low-concentration glucose

The genomic differences and evidence of local adaptation from the fitness assays suggest that these populations adapted differently depending on their local environments. In well-mixed liquid media, meant to isolate glucose uptake and metabolic efficiency from differences in growth due to movement behavior, growth across glucose concentrations depended on both evolutionary environment and spatial location (fig. 4). Patchy-edge subpopulations diverged significantly from patchy-center and uniform-edge subpopulations, whereas uniform-center and uniform-edge subpopulations did not differ. This contrast demonstrates that spatial position at the plate edge alone was insufficient to drive significant metabolic divergence; rather, specialization required the low-glucose regime unique to the patchy edge. Furthermore, local adaptation in the patchy environment appears to reflect, at least in part, a resource-use trade-off between scavenging when resources are scarce and versus rapid growth when resources are abundant. Previous experimental studies have documented adaptive trade-offs across distinct carbon sources (Jasmin & Kassen, 2007; Schick et al., 2015), while, interestingly, our results show that divergent selection can also generate trade-offs across concentrations of a single resource. Adaptation to resource scarcity has been associated with such costs in other microbial systems. Yeast evolved under glucose limitation outperformed their ancestor across several carbon-limited environments but grew more slowly than the ancestor when glucose was abundant, with amplification of high-affinity glucose transporter genes contributing to this cost (Wenger et al., 2011). Similarly, in glucose– and nitrogen-limited *Escherichia coli* populations, selection for improved nutrient scavenging favored mutations in the stress regulator *rpoS*, at the expense of general stress resistance (King et al., 2004; Notley-McRobb et al., 2002).

### Adaptive evolution of movement behavior

Changes in bacterial movement across the agar plates may also impact phenotypic differentiation and local adaptation in our evolved populations. Dispersion assays measuring movement bias toward a central glucose patch showed that chemotactic bias differed significantly between subpopulations evolved in different types of environments. Subpopulations evolved in the patchy environments exhibited a significantly positive movement bias toward glucose, while subpopulations evolved in the uniform environments did not differ significantly from unbiased movement. Furthermore, the subpopulations in the two types of environments have diverged the most, with the patchy edge subpopulations showing the highest average chemotactic bias and the uniform edge subpopulations the lowest chemotactic bias, significantly lower than that of the ancestor.

Previous works with *Escherichia coli* have shown that chemotaxis can accelerate population expansion through spatial environments by allowing cells to respond to attractant gradients they generate themselves through consumption (Cremer et al., 2019; Liu et al., 2019). In our system, the persistent glucose gradient surrounding the central patch provides a possible ecological context in which directed movement could influence access to resources. The importance of chemotactic bias for success in the patchy environment and, in particular, the edge-evolved subpopulations seems quite clear—when living in a patchy, resource-scarce environment, any efficiencies that allow for better locating those rare resources are an important advantage. The adaptive benefit of a decreased chemotactic bias in the uniform edge subpopulations is less clear, but could be a result of a trade-off with other adaptive traits or simply the loss of a metabolically expensive but neutral trait in an environment where actively locating resources is not necessary.

The specific impact of the recurrent mutations identified in genes previously associated with motility and observed chemotactic behavior in our experimental populations remains to be explored. Characterization of the movement of individual evolved genotypes, particularly those carrying candidate motility mutations, is currently underway and will help to determine how these genomic changes contribute to the observed population-level phenotypes.

### Connections between genomic and phenotypic changes

Mutations arising in the same gene across independent populations provide strong evidence of selection favoring similar functional outcomes (although variation in gene-specific mutation rates can also contribute, (Bailey et al., 2017)). In our experiment, two motility-associated regulatory genes show repeated mutations that are treatment and spatial location specific: *fleN* and *wspF*.

In patchy-center subpopulations, *fleN* accumulated six independent nonsynonymous mutations, with frequencies reaching up to 55.2%, and *fleN* mutations were absent from all other subpopulations. FleN is an anti-activator of FleQ, the master regulator of flagellar genes, and has been shown to maintain a single polar flagellum (Dasgupta et al., 2000; Dasgupta & Ramphal, 2001). Previous studies have shown that point mutations in *fleN* in *Pseudomonas* typically lock these normally monoflagellated cells into a multiflagellated state, reducing growth rates due to costly flagella biosynthesis. (van Ditmarsch et al., 2013(Li et al., 2025))(Migueles-Lozano et al., 2026). This tradeoff fits with our phenotypic data: patchy-center subpopulations retained the ancestral level of chemotactic bias toward glucose (Figure 5), but in liquid growth assays failed to show any significant growth gains in high glucose concentrations (Figure 4). In contrast, uniform-center subpopulations evolved faster growth at high glucose concentrations than patchy-center subpopulations, despite patchy-center subpopulations having evolved in a glucose-rich patch. Since motility offers no advantage in well-mixed liquid, a cost of producing additional flagella would be observed as slower growth in these liquid growth assays. However, not all *fleN* alleles carry a detectable growth cost (Migueles-Lozano et al., 2026), and the intermediate growth profile of patchy-center subpopulations may also reflect gene flow from the adjacent patch edge. Future work measuring flagellar number and growth dynamics in isolated genotypes carrying these specific alleles will allow us to distinguish between these possibilities.

On the other hand, an in-frame 3-bp deletion in *wspF* (*wspF* Δ3 bp) – the other highly parallel change we observed – was not detected at all in the patchy center, while reaching fixation in all patchy-edge subpopulations, intermediate frequencies (18–57%) in uniform-edge subpopulations, and low frequency in the uniform centers. The *wspF* gene codes for a methylesterase whose loss-of-function increases c-di-GMP production, suppresses flagellar motility, and promotes surface attachment (Bantinaki et al., 2007) (Güvener & Harwood, 2007; Hickman et al., 2005). In *P. fluorescens* SBW25, *wspF* is also the most frequent mutational target underlying the classic wrinkly spreader phenotype (Bantinaki et al., 2007; Lind et al., 2015; McDonald et al., 2009). Its high frequency in edge subpopulations regardless of treatment, and low frequency or absence in the centers, suggests selection imposed by the physical boundary of the plate rather than glucose availability. Because the *Wsp* system is activated by growth on surfaces (Güvener & Harwood, 2007; O’Connor et al., 2012), and the edge of the plate likely experiences greater evaporation and desiccation stress during incubation, cells at the edges may benefit from elevated c-di-GMP signaling, increasing polysaccharide production, cell adhesion, and water retention (Chang et al., 2007; Newell et al., 2011). It is possible that the wspF Δ3-bp allele also provides a general advantage to cells during our daily serial transfer process. Elevated c-di-GMP resulting from this mutation may help cells to adhere more effectively to the velvet replica stamp. However, the observed low frequency in uniform-center subpopulations and its absence from the patchy center suggests that selection for elevated c-di-GMP is weaker away from the edge – or perhaps even selected against due to trade-offs with motility or growth.

The presence of the same wspF Δ3-bp allele in both types of edge subpopulations also helps clarify some relationships between genotype and phenotype. Patchy-edge subpopulations showed the highest chemotactic bias toward glucose, whereas uniform-edge subpopulations showed the lowest, significantly less than the ancestor (Figure 5). Because both groups carry the wspF Δ3-bp mutation at high frequency, their divergent chemotaxis evolution is unlikely to be attributed to wspF alone but instead must reflect mutations that differ between the two edge subpopulation types. Similarly, the specialization of patchy-edge subpopulations for growth at low glucose concentrations in liquid (Figure 4), not shared by uniform-edge subpopulations, indicates that their metabolic adaptation arose independently of *wspF* mutations as well. Together, these results suggest that the wspF Δ3-bp deletion provides an advantage specific to the plate edge common to both treatments. As with *fleN*, assaying isolated genotypes with and without the *wspF* deletion and in combination with other mutations present in these subpopulations will allow for direct tests of the effects of these mutations on motility, growth, and fitness.

Beyond *fleN* and *wspF*, a third recurrent mutation showed a contrasting pattern. The same nonsynonymous mutation in PFLU0198, which encodes a predicted arylsulfatase, was detected in 12 of the 16 evolved subpopulations, across both treatments and spatial locations. Unlike *fleN* and *wspF*, its distribution was not associated with resource treatment or spatial location, suggesting that it may reflect general adaptation to the agar plate environment rather than to spatial resource heterogeneity. Why this mutation may be favored is unclear, because it remained at intermediate frequencies (approximately 12–20%) in the subpopulations. Further work is needed to determine whether it is beneficial.

### Conclusions

Taken together, our findings show that imposing spatial heterogeneity in the availability of a single resource increased genomic differentiation and drove adaptive divergence in resource-dependent growth dynamics, chemotactic behavior, and competitive fitness across a continuous environment. Persistent glucose gradients over the transfer period generated distinct selection regimes that drove local adaptation between center and edge subpopulations in the patchy environments. Parallel mutations in candidate motility-associated genes (*fleN* and *wspF*) suggest repeatable genetic responses to local spatial conditions. Future work exploring local demography and dispersal dynamics through models and direct experimental tests of the genotypes making up these diverse evolved populations will help quantify the contributions of divergent selection, drift, and gene flow. More broadly, these results highlight how the spatial arrangement of resources can drive specialization and shape divergent evolutionary trajectories even when populations occupy a continuous environment.

## Acknowledgements

C.O. and M.A. contributed to the design of the experimental setup; C.O. carried out the evolution experiment and fitness assays, performed all genomic analyses, and wrote the manuscript; O.A., D.K., Q.B. and N.O. performed phenotypic assays; and S.F.B. designed the experiment, contributed to data analysis, and wrote the manuscript.

## Data Availability

All raw sequencing reads will be deposited in the NCBI Sequence Read Archive, and all processed data and analysis code will be shared on Github prior to publication. Accession numbers and DOIs will be provided upon acceptance.

