## supplementary info for "Patchy resource distribution promotes phenotypic specialization and genomic differentiation in freely dispersing populations of *Pseudomonas fluorescens*"

**S1 - Characterizing the patchy plate environments**

**S1.1 Glucose diffusion in patchy plates**

*Methods.*To verify that a spatial glucose gradient persisted across the 24-h transfer interval in the patchy plate agar environments, four uninoculated patchy plates were created and incubated at 28 °C. One plate each was destructively sampled at 15 min, 4 h, 8 h, and 24 h, by extracting agar plugs at 0 cm, 2 cm, and 3.5 cm from the plate center using the wide end of a P200 pipette tip. Each extracted agar plugs was then melted in 3 mL of deionized water, and diluted appropriately (12,000× for the 0-cm 15-min sample; 600× for subsequent 0-cm samples; and 64× for 2-cm and 3.5-cm samples). Glucose concentrations were quantified colorimetrically in a Epoch 2 Microplate Reader (BioTek) using a commercial glucose assay kit (Abcam ab65333) according to the manufacturer’s instructions.

*Results.* The glucose assay showed that glucose does diffuse, as expected, over 24 h but still maintains a significant gradient (Fig.S1). Approximately 367 mM was placed in the 1-cm center patch when the plates were made, and at the first sampling timepoint (15 min after plate fabrication) the center measured at approximately 300 mM. Glucose continued to diffuse outward rapidly, with the patch concentration dropping further to 93 mM by 4 hours, and then slowed down with the central patch maintaining concentrations of approximately 78 mM and 41 mM at 8 hours and 24 hours, respectively. At 2 cm and 3.5 cm away from the center, glucose concentration rose slowly over the first 4 hours and then more rapidly for the remainder of the 24-hour period, reaching ~10 mM and ~0.3 mM, respectively, by 24 hours (Fig.S1). These data show that the patchy plate set-up maintained substantial resource heterogeneity over the daily transfer period, with an over 100-fold difference between center and edge after 24 hours.

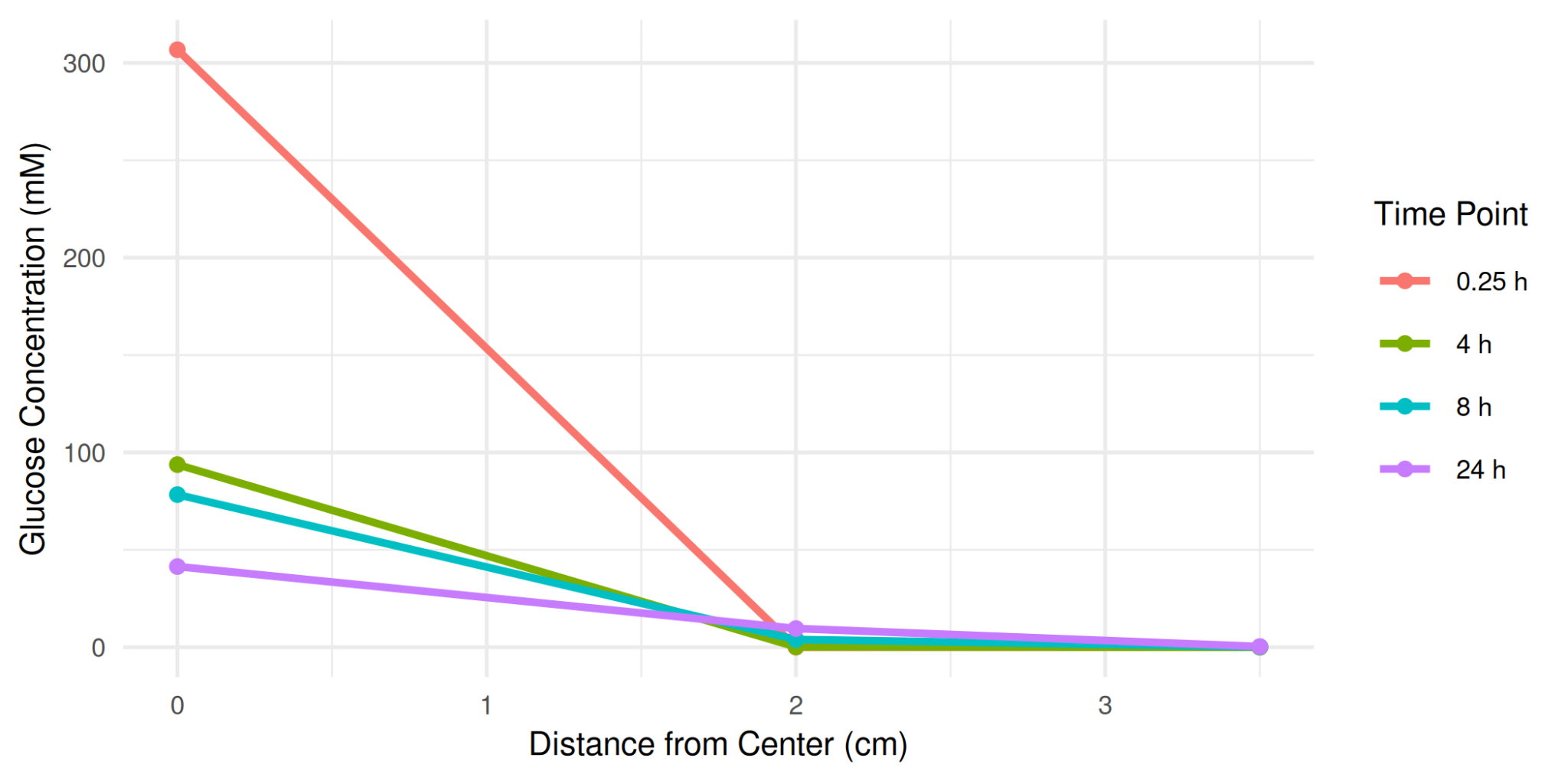

**Fig S1:** Glucose concentration (mM) across distance from the plate center. Points connected by lines show glucose measurements at 0.25, 4, 8, and 24 hours (red, green, blue, and purple, respectively) after plate fabrication.

**S1.2 Ancestral growth in low glucose conditions**

*Methods.* To confirm whether low-glucose edge regions could support population growth rather than acting strictly as ecological sinks, ancestral *Pf*-SBW25 was grown overnight in 5 mL LB at 28 °C with shaking, washed twice in sterile saline, and inoculated (5 µL into 145 µL) into M9 minimal medium containing 0.0 to 0.9 mM glucose in 0.1 mM increments (8 replicates per concentration). Optical density (OD600) was measured hourly for 24 h on an Epoch 2 Microplate Reader (BioTek). Baseline-corrected growth curves were fitted to a logistic model using the growthcurver package in R (Sprouffske & Wagner, 2016) to estimate intrinsic growth rate, carrying capacity, and inflection point.

*Results.* Growth kinetics of the ancestral Pf-SBW25 strain varied across the micromolar glucose gradient (Fig.S2). When cultured at 0.1 mM, populations exhausted their glucose supply by approximately hour 14, after which growth flatlined and gradually decreased (Fig. S2D). This early resource exhaustion and arrest was unique to the 0.1 mM treatment, with higher concentrations supporting sustained growth throughout the 24-hour period (Fig. S2D). Growth kinetic parameter estimation via Growthcurver demonstrated that the 0.1 mM glucose treatment yielded a higher intrinsic growth rate, approximately 0.63 hr-1, with tight replicate consistency, substantially exceeding subsequent concentrations (Fig. S2A). From 0.2 mM, with a growth rate of approximately 0.28 hr-1, to 0.9 mM, with a growth rate of approximately 0.34 hr-1, the intrinsic growth rate appeared to increase linearly (Fig. S2A). Carrying capacity doubled between 0.1 mM and 0.2 mM, rising from 0.04 to 0.08 OD600, after which incremental glucose additions produced more gradual gains (Fig. S2B). The inflection point remained relatively stable between 12 and 14 hours across the 0.2 mM to 0.9 mMr range, but shifted earlier to just over 8 hours for the 0.1 mM treatment (Fig. S2C).

These data show that Pf-SBW25 is able to grow at the sub-millimolar concentrations of glucose that cells are likely to encounter near the edges of the patchy plates, suggesting that edge subpopulations are not just made up of migrants from their neighboring center subpopulation on the same plate.

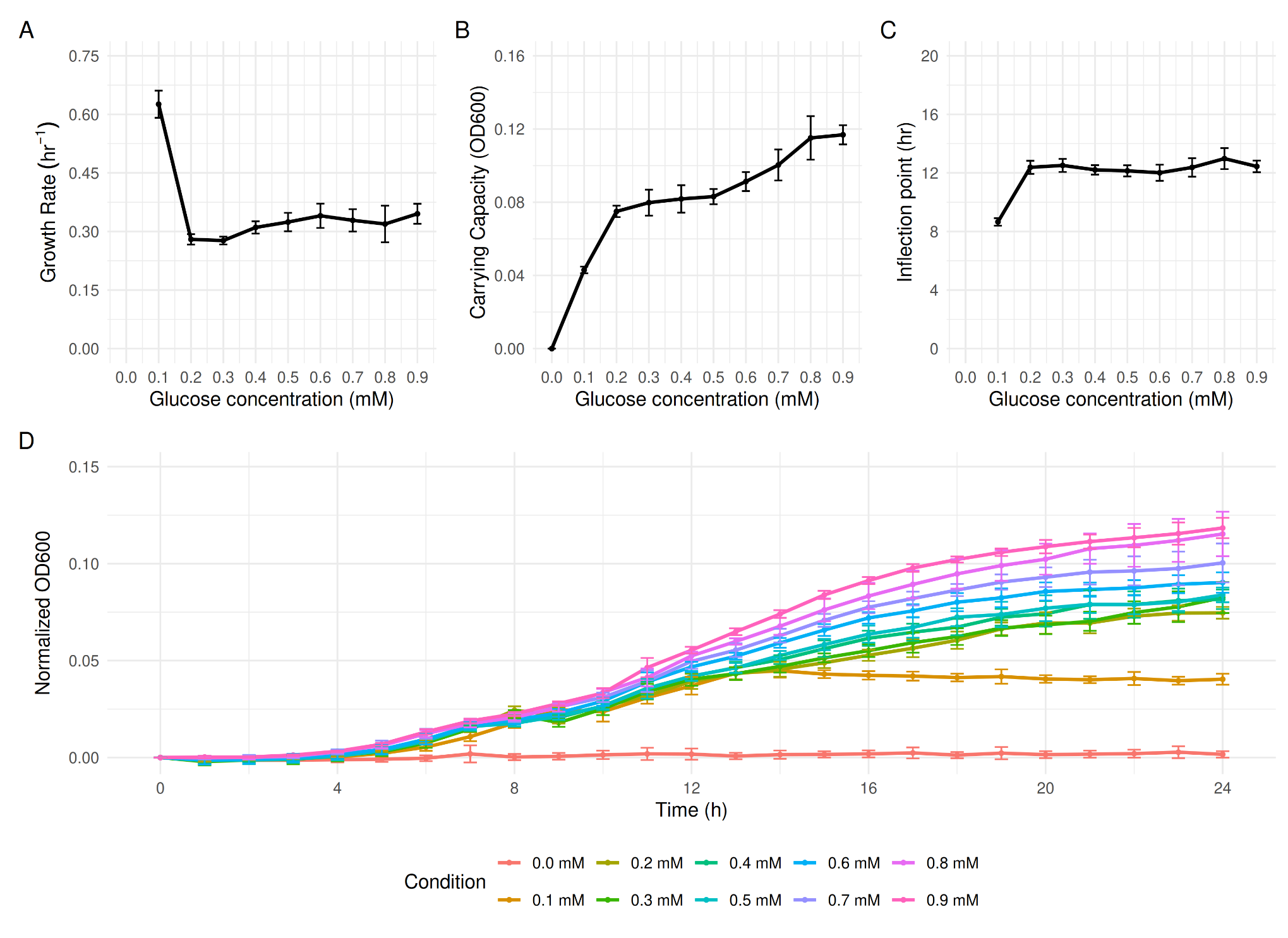

**Fig S2:** Growth curves and estimated growth parameters of ancestral Pf-SBW25 cultured in micromolar glucose supplemented media (A) Intrinsic growth rate, (B) carrying capacity, and (C) inflection point across glucose concentration, estimated from growth dynamics of ancestral Pf-SBW25 grown in liquid M9 minimal media supplemented with 0.0 - 0.9 mM glucose. Panel (D) shows the normalized OD600 growth curves over 24 hours. Error bars represent a 95% confidence interval across biological replicates (N = 8).

**S1.3 Ancestral movement across patchy plates**

*Methods:* To estimate how quickly cells move from the center to the edge of the plate, ancestral *P. fluorescens* SBW25 was inoculated (2 µL) onto the central glucose patch of four replicate patchy plates, prepared as for the evolution experiment. Sampling points were marked at 1, 2, 3, and 3.5 cm (the plate edge) from the inoculation point. Every 24 h, the surface of each plate was sampled at each distance with a sterile loop and streaked onto LB agar. After overnight incubation at 28°C, the presence of colonies indicated that cells had reached that distance. Each plate was then transferred to a fresh patchy plate by velvet replica plating, preserving its spatial orientation, as in the evolution experiment. Sampling continued daily for [10 days / until all replicates had reached the edge]. For each replicate and day, we recorded the furthest distance at which cells were detected.

*Results:* Cells were detected 1 cm from the inoculation point by day 2 in all replicates but took several more days to spread further, reaching 2 cm between days 4 and 6 and the plate edge (3.5 cm) between days 7 and 10 (mean 8.5 days; Fig. S3). Ancestral cells therefore move from the center to the edge over roughly a third of the 21-day evolution experiment, despite daily replica plating. This slow spread suggests that gene flow between center and edge subpopulations is present but limited, consistent with the genomic and phenotypic divergence we observed between neighboring center and edge subpopulations. Because detection relied on colony growth from surface samples, these times reflect when cells became detectable at each distance and may underestimate the arrival of rare early migrants.

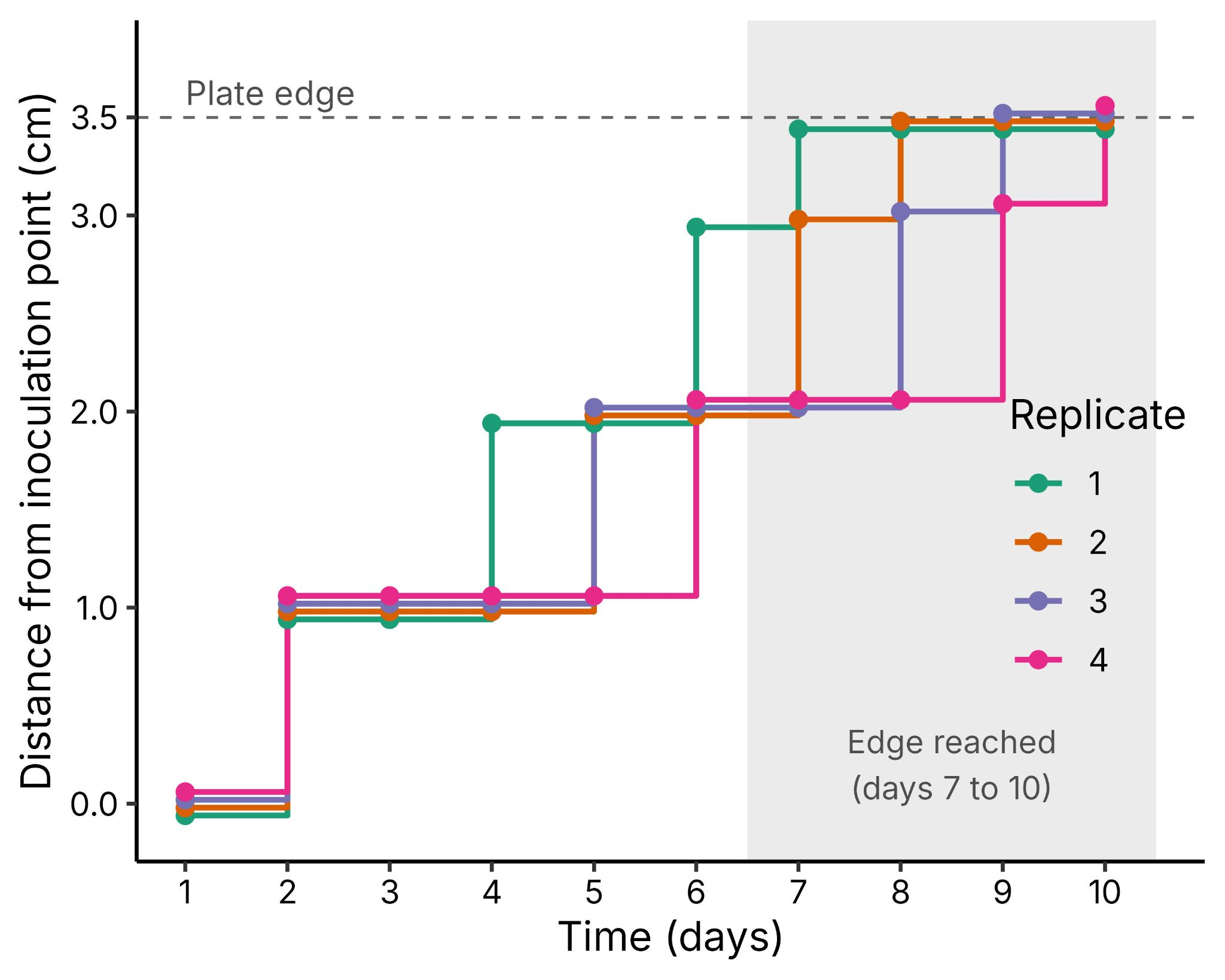

**Fig S3:** This figure shows the time required for ancestral *Pseudomonas fluorescens* SBW25 to migrate from the center to the edge of patchy plates. Lines show the furthest distance from the inoculation point (the central glucose patch) at which cells were detected each day for four replicate plates sampled at 1, 2, 3, and 3.5 cm. The dashed line marks the plate edge (3.5 cm), and the shaded region indicates the period over which all replicates reached the edge (days 7 to 10).

**S2 - Additional supplementary figure**

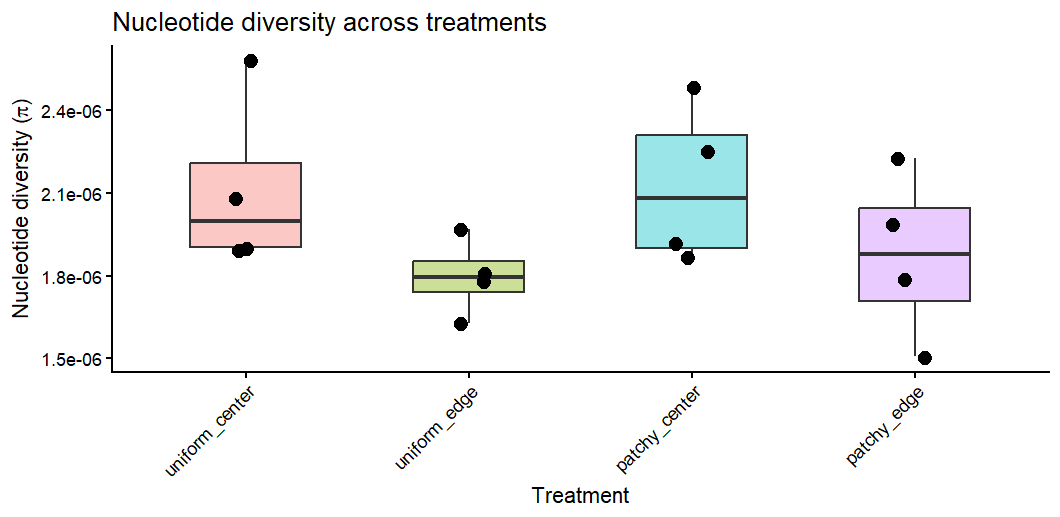

**Fig S4:** This figure shows nucleotide diversity (π) estimated using all recorded SNPs, including intergenic, synonymous, nonsynonymous, and pseudogene SNPs. Each point represents one evolved subpopulation, with four subpopulations per treatment–location group. Boxes show the median and interquartile range.
